# COMET: Inferring Cell-State Transitions and Gene Regulatory Networks from Unpaired Single-Cell Multiomics

**DOI:** 10.64898/2026.11.30.770306

**Authors:** Sharanya Chatterjee, Elliot Canter, Lingting Shi, Mingxuan Zhang, Aaron Zweig, Joshua Myers, Bianca Dumitrascu, Elham Azizi

## Abstract

Cell state transitions underlie fundamental biological processes like cellular differentiation, development, and disease, yet inferring their direction and associated regulatory programs from single-cell snapshots remains a major challenge. Most trajectory inference methods require prior biological knowledge to orient inferred trajectories. Splicing-based RNA velocity provides directional information but depends on reliable quantification of spliced and unspliced transcripts and assumptions about RNA kinetics. Integrating chromatin accessibility with gene expression provides complementary regulatory information, but connecting directed trajectories with continuously varying gene regulatory networks (GRNs) remains challenging, especially when modalities are measured in different cells. Here, we present COMET, a framework that integrates unpaired single-cell RNA sequencing (scRNA-seq) and single-cell ATAC sequencing (scATAC-seq) data to infer directed cell-state transitions and cell-specific GRNs. COMET orients trajectories using graph-based estimates of cell-state progression, with an origin selected based on chromatin-accessibility patterns. Where these estimates provide weak directional information, accessibility-expression residuals provide an additional local directional signal motivated by chromatin priming. In parallel, COMET learns motif-constrained, sparse cell-specific GRNs through a masked gene expression reconstruction objective, allowing inferred regulatory programs to vary continuously across cells and resolving the regulators associated with distinct cellular fates. These inferred GRNs also provide a regulatory-informed tilt to the trajectory, refining the direction of cell-state progression. Across diverse biological processes, COMET recovers biologically meaningful trajectories while characterizing regulatory programs associated with various cellular fates, providing an interpretable framework for connecting chromatin dynamics, gene regulation, and cell-state transitions from unpaired data.

## 1 Introduction

Cellular states change continuously throughout differentiation, development, and disease, following trajectories shaped by dynamic regulatory programs. A primary goal of single-cell genomics is to reconstruct both the direction of these cell-state transitions and the regulatory programs driving them. Connecting cell-state progression to changes in gene regulation helps clarify normal fate decisions, as well as how aberrant transitions emerge and persist in diseases like cancer [1].

Trajectory inference has become a widely used framework for reconstructing cell-state progression from single-cell RNA-sequencing (scRNA-seq) snapshots. Methods such as Monocle [2], Slingshot [3], diffusion pseudotime [4], and Palantir [5] reconstruct cell-state relationships from transcriptional variation, while PAGA [6] reconstructs connectivity among cell populations. However, determining a biological starting point for these methods generally requires manually choosing initial state or using an additional directional information. RNA velocity addressed this limitation by inferring transcriptional dynamics from spliced and unspliced transcripts [7], with subsequent extensions to dynamical modeling, vector-field reconstruction, and fate mapping [8–10]. But RNA velocity estimates can be sensitive to transcript coverage, preprocessing choices, and underlying kinetic assumptions, which potentially yields inconsistent or inverted trajectories [11]. Other methods obtain directional information from different biological or experimental sources. For example, CytoTRACE estimates differentiation potential from transcriptional diversity [12], while Waddington-OT connects cell populations sampled at successive experimental time points [13]. The diversity of these approaches illustrate the importance of identifying biologically informative sources of directionality and understanding their underlying assumptions.

An alternative source of directional information lies upstream of transcription in the epigenome. During differentiation, chromatin accessibility at lineage-associated loci can precede the expression of linked genes, which provides evidence of chromatin priming. This temporal relationship provides a biological signal for inferring cell-state progression, as shown through chromatin potential in joint RNA–ATAC profiling [14]. Frameworks such as MultiVelo [15] draw on this relationship by modeling coupled chromatin accessibility and transcriptional kinetics. MultiVelo can accommodate unpaired measurements via computational matching of RNA and ATAC profiles, but its kinetic formulation relies on spliced and unspliced transcript abundances. Meanwhile, multi-omic integration methods such as Seurat WNN and MOFA+ [16, 17] help integrate complementary molecular modalities, while approaches such as LIGER and GLUE [18, 19] align independently profiled cell populations. Methods like scDART do a similar cross-modal integration while preserving continuous trajectory structure [71]. However, cross-modal alignment and trajectory preservation are distinct from explicitly leveraging the accessibility–expression asynchrony as a source of directional information. Utilizing this relationship from unpaired measurements without relying on RNA splicing dynamics could substantially expand the applicability of epigenome-informed trajectory inference.

Beyond just determining direction, understanding cell-state transitions requires understanding changes in the underlying gene regulatory networks (GRNs) change as cells progress between states. Established GRN inference methods, including SCENIC [20], GRNBoost2 [21], CellOracle [22], SCENIC+ [23], Pando [24], and FigR [25], infer candidate transcription factor (TF)–target relationships from gene expression, often supplemented by sequence or chromatin accessibility information. These methods differ in their ability to capture regulatory heterogeneity between cell states. SCENIC evaluates regulon activities at single-cell resolution, while scMTNI relates cell-type-specific networks through lineage priors [20, 27]. Other approaches model regulatory variation along trajectories, like Dictys [66], or infer cell-specific networks from paired or unpaired RNA–ATAC data, like ScReNI [67]. Meanwhile, methods like scKINETICS, which simultaneously estimates a governing GRN and per-cell transcriptional velocities using a kinetic model [68], couple regulatory inference with cell-state dynamics. Despite these advances, integrating epigenome-derived directional information with continuously varying cell-specific regulatory networks from unpaired RNA–ATAC measurements remains challenging. Addressing this gap would enable not only the reconstruction of cell-state transitions, but also the nomination of candidate regulatory programs associated with these transitions.

Here we present COMET, a computational framework that integrates unpaired scRNA-seq and single-cell ATAC-sequencing (scATAC-seq) data to infer directional cell-state trajectories and cell-specific GRNs. Motivated by chromatin priming, COMET derives a local directional signal, termed *chromatin lead*, from the displacement between inferred accessibility- and transcription-associated cell states, without requiring experimentally paired measurements or RNA splicing kinetics. COMET integrates these local directional cues with a graph-based cell-fate commitment score inspired by transition-path theory [28, 72] to construct a globally coherent representation of cell-state progression. The origin of this progression is identified using a chromatin-entropy potency prior rather than user-specified cell-type labels. In parallel, COMET infers cell-specific GRNs through a masked gene-expression reconstruction objective, leveraging chromatin accessibility and TF motif information to constrain candidate regulatory interactions. This formulation allows regulatory network weights to vary across cell states. The inferred GRNs further inform trajectory direction through a regulatory-informed refinement, linking regulatory variation with cell-state progression. Across diverse biological systems, COMET reconstructs directional trajectories consistent with established lineage relationships and identifies regulatory programs consistent with known lineage regulators, without requiring cell-type labels in inference.

By integrating chromatin-derived directional information, cell-fate progression, and dynamic gene regulation under a single label-free framework, COMET extends interpretable directional trajectory inference to independent single-cell transcriptomic and epigenomic datasets. This framework provides a way to investigate not just how cells transition between states, but also how their regulatory architecture evolves throughout these transitions, facilitating discovery of candidate regulatory programs underlying both normal differentiation and aberrant cell-state transitions in disease.

## 2 Results

### 2.1 Joint inference of single-cell gene regulatory networks and cell-state dynamics from multimodal data

To recover both the direction of cell-state transitions and their associated regulatory programs, we developed COMET (Inferring Cell-State Transitions and Gene Regulatory Networks from Unpaired Single-Cell Multiomics), a framework that integrates unpaired scRNA-seq and scATAC-seq profiles from the same biological system (Fig. 1). COMET places RNA cells in a shared low-dimensional cell-state space [29] and transfers chromatin accessibility to each RNA cell by matching pseudobulk expression profiles to their most similar ATAC cells (§4). It then infers two linked outputs: a gene regulatory network for every cell (Fig. 1A) and a directed displacement field over the cell-state manifold (Fig. 1B). Cell-type annotations are withheld during inference and are used only for visualization and evaluation.

**Fig. 1.**
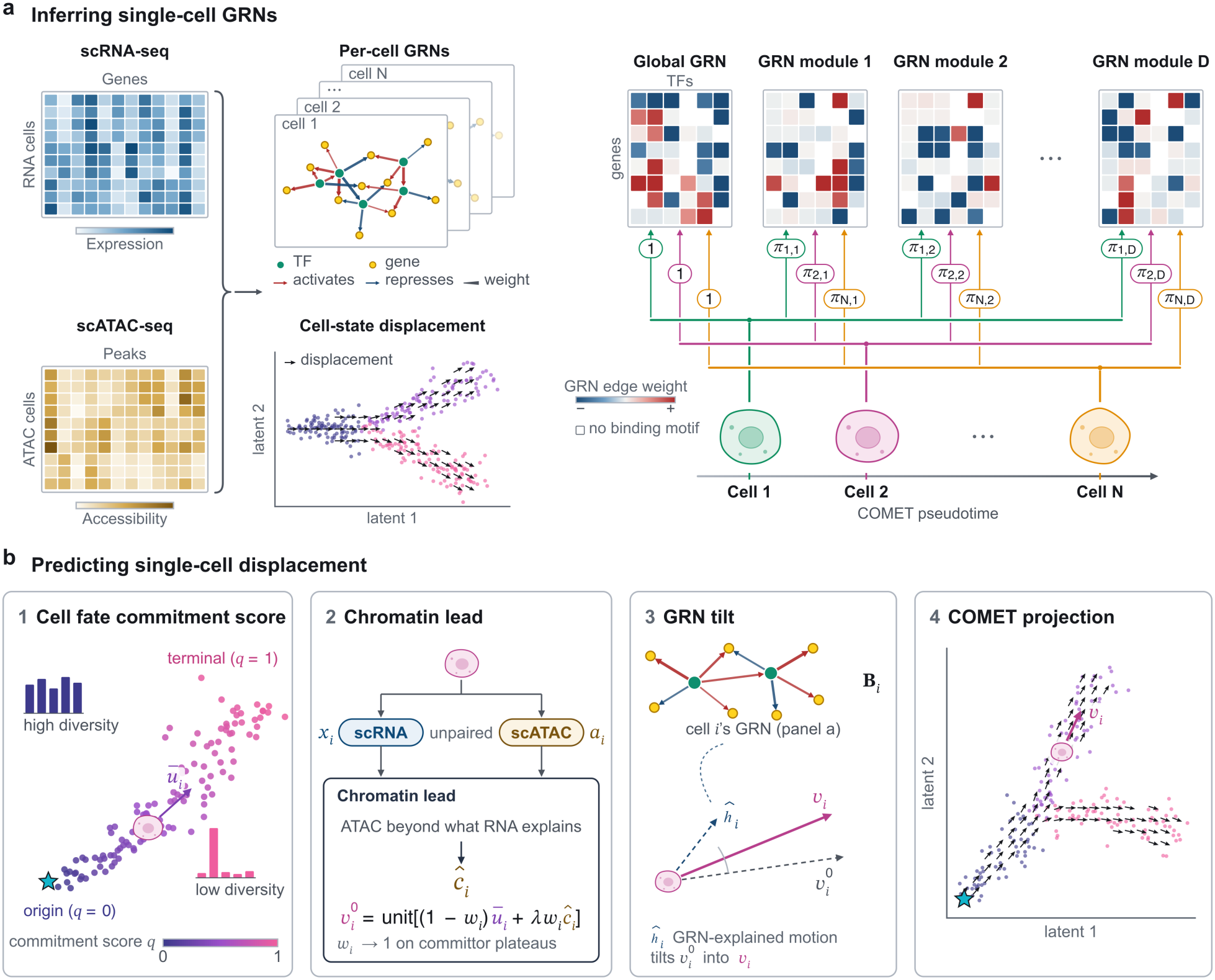
COMET infers direction of cell-state transitions and the regulatory programs that drive them. **(a)** Inferring single-cell GRNs. Unpaired scRNA-seq and scATAC-seq profiles are integrated to infer a GRN for every cell and a cell-state displacement field (left). Each cell’s GRN combines a global network with *D* motif-constrained regulatory modules, weighted by cell-specific mixing weights *π*; cells are ordered by COMET pseudotime (right). Heatmap color: signed edge weight (white: no binding motif). **(b)** Predicting single-cell displacement. (1) Cell fate commitment score *q*: the harmonic committor between the origin (*q* = 0; high chromatin diversity) and terminal states (*q* = 1; low diversity); **ū**_*i*_: gene-space direction of increasing *q*; star: origin. (2) Chromatin lead *ℓ*_*ig*_: accessibility beyond what current expression explains, with *ρ*_*g*_ the per-gene ATAC–RNA coupling; its projected, forward-only direction **ĉ**_*i*_ is blended with **ū**_*i*_ on committor plateaus (*w*_*i*_ → 1) to give 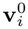. (3) GRN tilt: ridge regression of 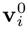 onto cell *i*’s signed regulons **B**_*i*_ gives regulon coefficients **a**_*i*_; the field is tilted toward the GRN-explained motion **ĥ**_*i*_ within an angle of at most arcsin *λ*_*G*_. (4) COMET projection of the final field **v** onto a two-dimensional embedding; star: origin. Panels are schematic.

COMET represents the regulatory program of cell *i* as a signed TF–gene matrix **W**^(*i*)^, composed of a global network shared by all cells and *D* regulatory modules with cell-specific weights ***π***_*i*_ (Fig. 1A). Candidate edges are restricted to TF–gene pairs in which a motif for the TF occurs in a peak linked to the gene, and the module weights are produced by an encoder of each cell’s expression that is initialized from the geometry of the cell-state manifold. All parameters are learned with a masked reconstruction objective, in which held-out genes are predicted from the remaining TF inputs through the cell’s own network, together with sparsity and chromatin-accessibility penalties (§4.4). Because the module weights vary smoothly across the manifold, regulatory programs change continuously along a trajectory rather than switching at cluster boundaries, while every edge remains an explicit, signed linear coefficient.

To orient trajectories, COMET computes a cell fate commitment score *q*_*i*_ *∈* [0, 1], the harmonic committor on a *k*-nearest-neighbor graph: the probability that a random walk from cell *i* reaches a terminal state before returning to the origin (Fig. 1B, box 1). The origin is identified without labels as the cells with the broadest and most uniform chromatin accessibility, through consensus across clustering resolutions, and terminal states as low-diversity cells distant from the origin (§4.5). The gene-space direction of increasing *q*, **ū**_*i*_, gives a globally consistent orientation. In regions where *q* is locally flat and this direction is uninformative, COMET draws on a chromatin lead: the accessibility not explained by current expression at matched pseudobulk resolution, a quantity motivated by lineage priming (Fig. 1B, box 2; §4.7). The lead is restricted to the local expression manifold and to directions away from the origin, and is blended with **ū**_*i*_ only on committor plateaus, giving a GRN-independent field 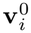 (§4.8). COMET then regresses 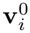 onto each cell’s signed regulons to obtain per-regulon coefficients, and tilts the field within a bounded angle toward the motion that the cell’s own regulators explain (Fig. 1B, box 3; §4.9). The resulting field **v**_*i*_ is projected onto a two-dimensional embedding for visualization (Fig. 1B, box 4).

Two properties of this construction guide interpretation. First, *q* is a graph-derived ordering rather than a measured probability of differentiation, and **v**_*i*_ is a unit direction field rather than a kinetic rate. Second, direction rests on explicit modeling assumptions: that the origin has broad chromatin accessibility (the sign of this prior can be reversed when the least-differentiated state is comparatively closed), that accessibility precedes expression, and that progression is directed away from the origin. These are assumptions rather than guarantees, so we evaluate the inferred orderings against orthogonal references in the following sections.

COMET needs no annotated cell states or clusters, no user-specified start cell, and no prior on the number of branches or terminal states: the origin is identified from chromatin accessibility, and terminal states emerge from the geometry of the cell-state manifold. Direction is inferred without spliced and unspliced transcript counts or RNA kinetics, and from unpaired scRNA-seq and scATAC-seq, allowing for extension of directional analysis to the large body of existing unpaired data. Rather than one network per cluster, COMET learns a GRN for every cell, so that regulatory programs vary continuously along the inferred trajectory. These networks remain interpretable by design: each edge is an explicit, signed coefficient restricted to motif-supported TF–gene pairs. Finally, COMET links the two outputs at single-cell resolution: by expressing each cell’s predicted displacement in terms of its own regulons, it identifies the TFs that account for the direction in which that cell is moving.

### 2.2 COMET resolves lineage-specific regulatory programs during hematopoietic differentiation

To investigate whether COMET resolves lineage-specific regulatory programs and their variation across individual cells, we analyzed 2,671 cells from the Paul et al. mouse hematopoietic differentiation dataset [30]. The Decipher embedding organized erythroid cells separately from granulocyte and monocyte populations, with megakaryocyte–erythroid progenitors (MEPs), granulocyte–monocyte progenitors (GMPs), late GMPs, and megakaryocytes occupying distinct intermediate or lineage-associated regions (**Fig. 2a**). This organization is consistent with the transcriptional heterogeneity and lineage priming described in the original study.

**Fig. 2.**
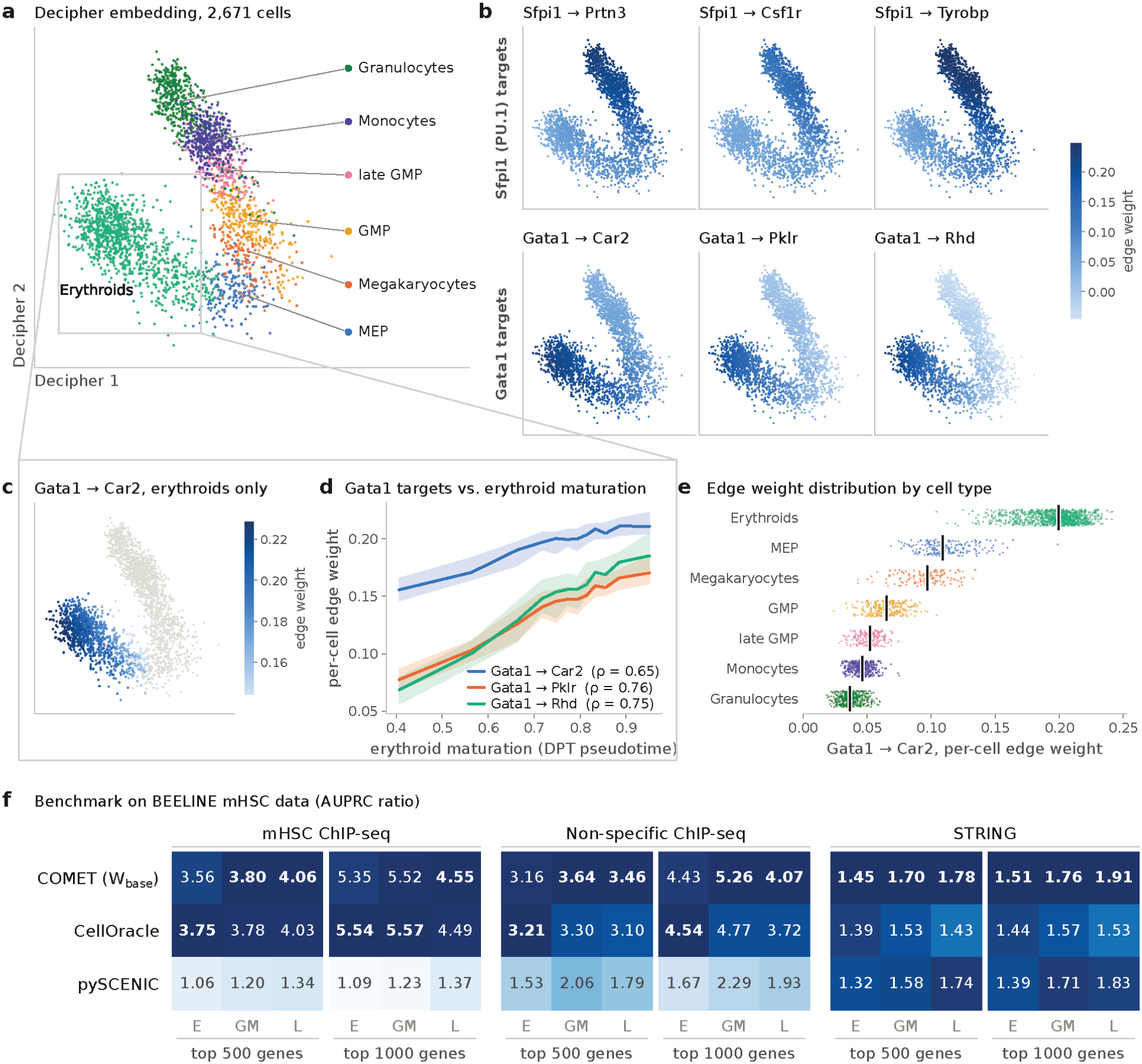
COMET recovers lineage-associated and maturation-dependent regulatory interactions in mouse hematopoiesis. **(a)** Decipher embedding of 2,671 cells [30] colored by annotated population (MEP: megakaryocyte–erythroid progenitor; GMP: granulocyte–monocyte progenitor). **(b)** Inferred per-cell edge weights for three Sfpi1 (PU.1) targets (*Prtn3, Csf1r, Tyrobp*) and three Gata1 targets (*Car2, Pklr, Rhd*) on the same embedding (darker blue: higher weight). **(c)** Gata1–*Car2* edge weights in erythroid cells (other cells: gray). **(d)** Median per-cell edge weights for the three Gata1 targets along erythroid maturation (DPT; shading: interquartile range; legend: Spearman’s *ρ*). **(e)** Gata1–*Car2* weight distributions across populations (points: single cells; black ticks: group medians). **(f)** Benchmark of COMET base network (**W**_base_) vs. CellOracle [22] and pySCENIC [20] on BEELINE mHSC data [43]: AUPRC ratio (relative to random predictor) against cell-type-specific ChIP-seq, non-specific ChIP-seq, and STRING references for erythroid (E), granulocyte–monocyte (GM), and lymphoid (L) subsets (top 500 or 1,000 variable genes). Bold: best method per column.

COMET infers a separate GRN for each cell, composed of the shared base network and a cell-specific combination of residual modules, so every TF–target edge has a weight in every cell. We selected six TF–target pairs to display, focusing on Gata1 and Sfpi1 (PU.1) [69, 70], regulators associated with erythroid and granulocyte–monocyte differentiation, respectively. Per-cell weights of the six edges are shown on the Decipher embedding using a shared color scale (**Fig. 2b**).

Sfpi1–*Prtn3*, Sfpi1–*Csf1r*, and Sfpi1–*Tyrobp* weights were enriched along the granulocyte–monocyte branch (**Fig. 2b**), consistent with experimental evidence for PU.1 regulation of each target: a PU.1 element is required for *PRTN3* promoter activity in myeloid cells, and a PU.1-bound enhancer lies within murine *Prtn3* [34, 41]; PU.1 binds the *Csf1r* promoter and FIRE enhancer and is required for *Csf1r* expression in myeloid progenitors [35]; and promoter mutagenesis and perturbation assays, mainly in microglia and macrophage lines, support PU.1 regulation of *Tyrobp* [36, 42].

Conversely, Gata1–*Car2*, Gata1–*Pklr*, and Gata1–*Rhd* weights were enriched along the erythroid branch. In erythroid cells, an LDB1-complex-bound enhancer, the complex through which GATA1 and TAL1 mediate long-range contacts, activates *Car2* by looping to its promoter [31]. The erythroid *Pklr* promoter contains a functional GATA site [32], and in human cells, deleting the GATA1 motif in the *PKLR* promoter or nearby GATA1/TAL1-bound elements sharply reduces *PKLR* expression [38, 37]. For *Rhd*, GATA1 motifs support erythroid regulation of the human *RHD*/*RHCE* loci, although direct GATA1 regulation of mouse *Rhd* has not been shown [39, 33, 40].

To assess whether cell-specific GRNs resolve regulatory heterogeneity beyond discrete lineage identities, we examined Gata1–*Car2* edge weights within erythroid cells, which varied substantially across the population (**Fig. 2c**). When erythroid cells were ordered by maturation using diffusion pseudotime (DPT) [4], the weights of all three Gata1 edges increased (Fig. 2d), consistent with the acquisition of metabolic and membrane-associated erythroid programs during maturation, including the experimentally characterized *Car2* enhancer and *Pklr* promoter mechanisms [31, 32, 38, 37]. Across annotated populations, Gata1–*Car2* weights were highest in erythroid cells, intermediate in MEPs and megakaryocytes, and lowest in GMP-derived myeloid populations (**Fig. 2e**). Together, these results show that COMET’s cell-specific GRNs capture both lineage-associated regulatory programs and continuous, maturation-associated variation in regulatory strength within a lineage.

To check the accuracy of the inferred GRNs, we used the BEELINE benchmark [43] on three mouse hematopoietic lineages from Nestorowa et al. [44]: erythroid (E), granulocyte–monocyte (GM) and lymphoid (L). For each lineage we kept the 500 or 1,000 most variable genes and scored predicted edges against three reference networks: lineage-matched ChIP-seq, non-specific ChIP-seq and STRING [61]. We compared COMET’s shared base network **W**_base_ with CellOracle [22] and pySCENIC [20], using the AUPRC ratio (AUPRC divided by that of a random predictor). AUPRC was computed as average precision. For both COMET and CellOracle, scATAC-seq measurements were obtained from the bone marrow dataset of the Mouse sci-ATAC-seq Atlas [46].

It is worthwhile to mention that CellOracle and pySCENIC infer a single global network, and the reference networks are global as well. COMET instead targets cell-specific GRNs, and **W**_base_ captures only the regulation shared across cells. Thus, our goal was not to outperform these methods but to confirm that **W**_base_ is of comparable quality (**Fig. 2f**).

### 2.3 COMET infers directed trajectories across tissues, species, and disease

Having shown that COMET’s per-cell networks recover lineage-specific regulation, we asked whether the same model recovers the *direction* of differentiation. We benchmarked COMET against scKINETICS [68], which infers regulatory velocity from a GRN-based kinetic model, and CellRank [10], which builds fate maps from RNA velocity [8], reporting each baseline’s best variant. Annotations were used only to define reference lineage trees, against which we scored pseudotime ordering (pairwise AUC; 0.5 is chance) and forward transport toward descendant states on neighborhood graphs in the Decipher latent space and in gene-expression PCA space (§4.11).

On the mouse myeloid progenitors of Paul et al. [30] (**Fig. 3a**), COMET placed its origin among progenitors, recovered both branches (AUC 0.96) and gave the strongest forward transport (0.44 and 0.24), whereas scKINETICS ordered the system largely backwards (AUC 0.20) and CellRank was intermediate (0.61). We then moved upstream, to human CD34^+^ hematopoiesis from Velten et al. [45] (**Fig. 3b**) and mouse HSPCs from Nestorowa et al. [44] (**Fig. 3c**), whose chromatin was profiled in separate studies [47, 46], so the modalities share neither cells nor donors. Neither dataset provides spliced and unspliced counts, precluding CellRank. COMET placed its origin among the most primitive cells and was best or tied on all six scores, with markedly stronger transport (Decipher) in mouse HSPCs (0.35 vs. 0.02 for scKINETICS).

**Fig. 3.**
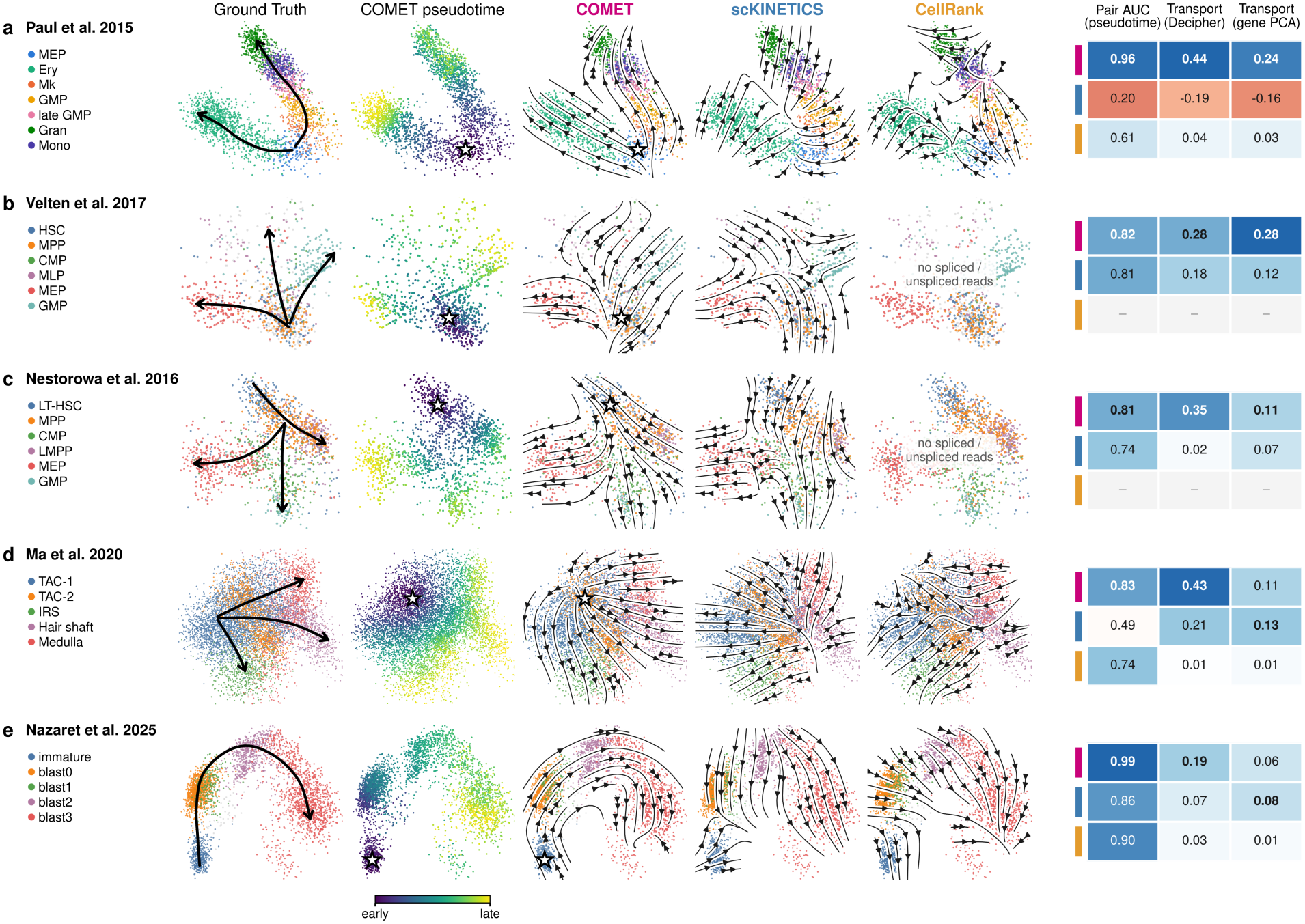
COMET recovers differentiation direction across five paired and unpaired datasets. Rows: mouse myeloid progenitors [30], human hematopoiesis [45], mouse HSPCs [44], mouse hair follicle (SHARE-seq) [14], and AML sample 08H089 [29]. Columns (left to right): annotated reference lineage tree (arrows); COMET pseudotime (purple: early, yellow: late, star: origin); displacement field streamlines (COMET, scKINETICS [68], CellRank [10]) projected onto Decipher embeddings; benchmark scores. Scores (COMET is magenta; scKINETICS is blue; CellRank is orange): pairwise AUC (probability descendant state has later pseudotime than ancestor; 0.5: chance) and forward transport (excess probability mass moved toward descendant vs. ancestor states; 0: no directional preference, negative: backward) on neighborhood graphs in Decipher latent or gene-expression PCA space. Best-performing baseline variants shown. CellRank requires spliced/unspliced counts, unavailable for human hematopoiesis and mouse HSPC datasets (–). Annotations used only for evaluation.

Outside hematopoiesis, on the SHARE-seq hair follicle of Ma et al. [14] (**Fig. 3d**), COMET placed its origin in transit-amplifying cells and achieved the highest pairwise AUC (0.83, vs. 0.74 for CellRank and 0.49 for scKINETICS) and latent-space transport (0.43). Finally, we turned to disease, using matched but unpaired scRNA-seq and scATAC-seq from an AML patient sample from Nazaret et al. [29] (**Fig. 3e**), annotated from immature cells to progressively more mature blast stages. Because the default assumption that the least-differentiated cells have the broadest chromatin accessibility need not hold in cancer, we reversed the origin prior for this sample, the only dataset-specific modeling assumption in COMET. COMET ordered the blast stages almost perfectly (AUC 0.99, vs. 0.90 for CellRank and 0.86 for scKINETICS) and had the strongest Decipher latent-space transport (0.19).

COMET infers trajectories with minimal user input: it identifies the origin from chromatin accessibility (outperforming CytoTRACE 2; **Fig. S1**), lets terminal states emerge from the cell-state manifold, and uses cell-type labels only for evaluation. Direction is anchored by a transition-path committor between the origin and the terminal states [28]; chromatin priming refines direction only where this score is flat, and is switched off automatically when accessibility and expression are weakly coupled. The GRN-based tilt refines it further (**Fig. S2**). Together, these results show that COMET recovers coherent differentiation trajectories across developmental and disease contexts without paired multiomic measurements, splicing information, or predefined lineage structures.

### 2.4 Per-cell GRNs reveal regulatory rewiring at leukemic and normal lineage transitions

Having shown that COMET recovers coherent differentiation trajectories, we next asked how regulatory programs change along them. By assigning each cell both a trajectory position and a gene regulatory network (GRN), COMET enables us to identify where regulatory rewiring occurs and which transcription factors (TFs) are associated with these transitions.

We first examined the AML sample, in which COMET recovered progression from immature cells through successive blast stages. We quantified rewiring as the Frobenius norm of the difference between mean GRNs in adjacent pseudotime bins, capturing changes across inferred TF–target edges. Rewiring peaked at the immature-to-blast0, blast1-to-blast2, and blast2-to-blast3 boundaries (**Fig. 4a**), despite cell-type annotations being excluded from inference. We focused on the earliest and latest transitions to characterize their associated regulatory programs.

**Fig. 4.**
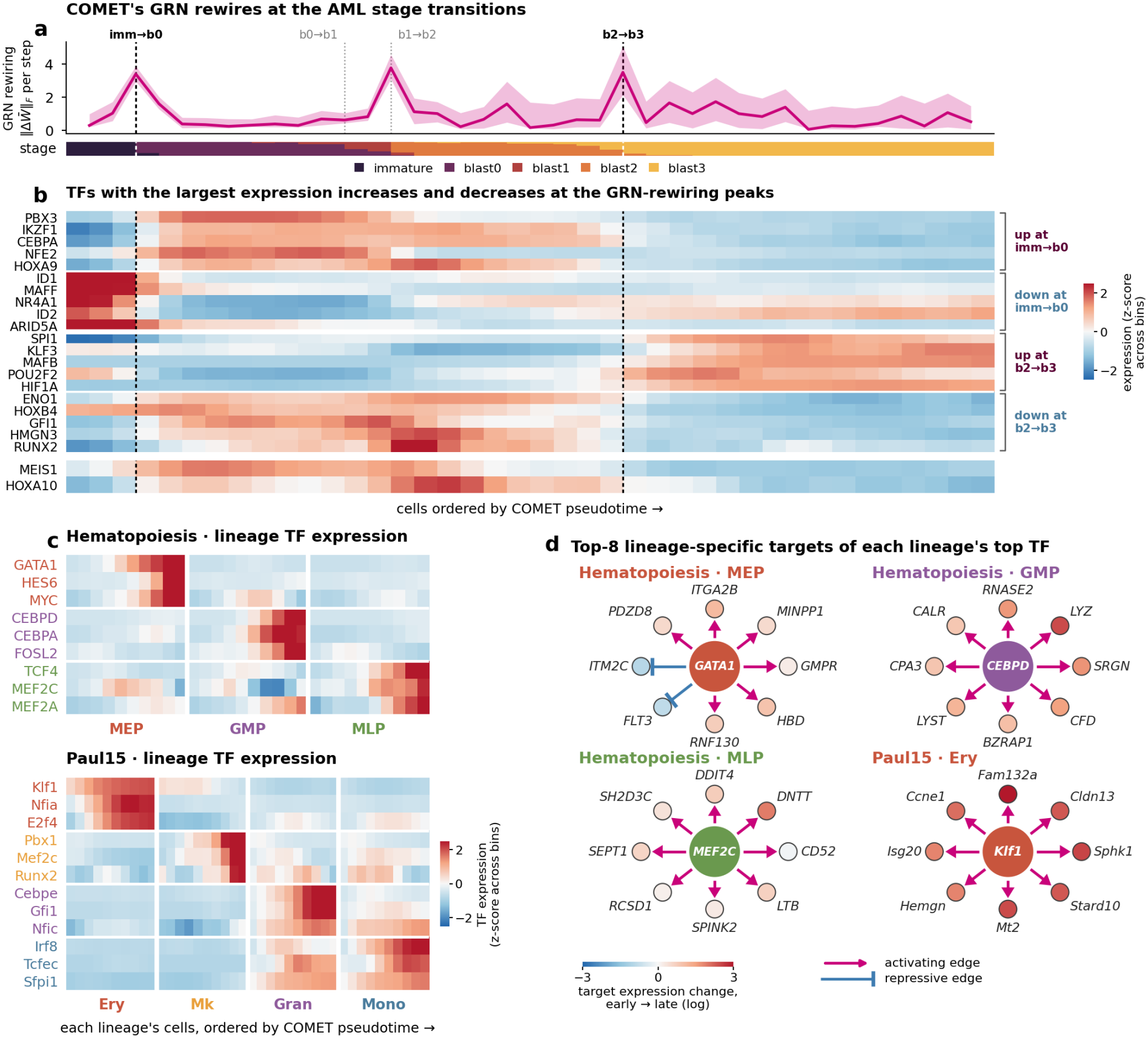
Per-cell GRNs localize regulatory rewiring to lineage transitions in AML and normal hematopoiesis. **(a)** AML GRN rewiring: Frobenius norm of mean cell-specific network change across consecutive COMET pseudotime bins (shading: 95% bootstrap interval). Dashed lines: annotated stage boundaries (bold: transitions in b); bottom bar: bin stage composition from immature cells to blast3. **(b)** Z-scored expression across bins for TFs with largest increases/decreases at immature→blast0 and blast2→blast3 rewiring peaks, plus HOXA9-program genes *MEIS1* and *HOXA10*; cells ordered by COMET pseudotime. **(c)** Lineage TF expression along COMET pseudotime in human hematopoiesis (top: MEP, GMP, MLP lineages) and mouse myeloid progenitors (bottom: erythroid, megakaryocyte, granulocyte, monocyte lineages). **(d)** Top 8 lineage-specific targets of a leading TF per lineage (GATA1, MEP; CEBPD, GMP; MEF2C, MLP; Klf1, mouse erythroid). Arrows: activating edges; bars: repressive edges. Node color: target expression change from early to late pseudotime (log scale).

At each transition, we ranked expressed TFs by their standardized expression changes between adjacent bins, independently of known AML regulators (**Fig. 4b**). At the immature-to-blast0 transition, *HOXA9, PBX3, MEIS1*, and *HOXA10* increased, consistent with the HOXA9–MEIS1–PBX3 program implicated in leukemogenesis [49–51]. The myeloid regulator *CEBPA* also increased [52], whereas *ID1* and *ID2* decreased. At the blast2-to-blast3 transition, *SPI1* (PU.1) [35] and *MAFB* [53] increased, while the HOX/MEIS program and the granulocytic regulator *GFI1* [54] declined, consistent with a shift toward monocytic differentiation [48]. These expression changes nominate candidate regulators associated with the transitions.

We next examined whether COMET recovers known lineage regulators in normal hematopoiesis (**Fig. 4c,d**). We ranked TFs using a driver score combining their expression trend along each lineage with specificity to its terminal cell type (§4.14). In human hematopoiesis [45], *GATA1* increased in MEP-lineage cells, *CEBPA* and *CEBPD* in GMPs, and *MEF2C* and *TCF4* in MLPs. In mouse myeloid progenitors [30], *Klf1* increased in erythroid cells, *Cebpe* and *Gfi1* in granulocytes, and *Irf8* and *Sfpi1* in monocytes, consistent with their established roles [55–57, 54, 58]. Using COMET’s cell-specific GRNs, we ranked TF–target edges that strengthened along each lineage more than in alternative lineages (**Fig. 4d**). GATA1’s predicted targets included megakaryocyte–erythroid genes (*ITGA2B, HBD*) with positive inferred coefficients and the progenitor gene

*FLT3* with a negative coefficient, consistent with GATA1’s established role in erythroid differentiation [69]. CEBPD’s predicted targets in GMPs included granule and lysosomal genes (*LYZ, RNASE2, SRGN, LYST*), while MEF2C’s predicted targets in MLPs included lymphoid genes (*DNTT, LTB, CD52*), consistent with its role in promoting lymphoid fate [60]. Together, these results suggest that COMET captures lineage-associated regulatory programs and their predicted downstream targets across normal hematopoiesis.

## 3 Discussion

COMET integrates unpaired scRNA-seq and scATAC-seq to jointly infer directed cell-state trajectories and cell-specific GRNs. Across hematopoiesis, hair follicle differentiation, and AML, COMET recovered biologically coherent trajectories without requiring cell-type labels, predefined origins, or RNA splicing information.

A key contribution is the coupling of chromatin-informed directionality with continuously varying, interpretable GRNs. Chromatin accessibility anchors trajectory orientation, while the committor and chromatin lead provide complementary directional information. Cell-specific, motif-constrained GRNs capture regulatory heterogeneity and connect inferred cell-state displacement to candidate regulatory programs.

Our findings further show that per-cell networks recover lineage- and stage-associated regulation consistent with prior experimental work. In mouse myeloid progenitors, COMET assigned GATA1 and PU.1 targets to erythroid and granulocyte–monocyte branches, respectively, and GATA1–target weights increased with erythroid maturation, consistent with enhancer and promoter studies of *Car2* and *Pklr* [31, 38]. In AML, GRN rewiring concentrated at stage boundaries, accompanied by increased expression of *HOXA9, PBX3* and *MEIS1* at the earliest transition, a program associated with leukemogenesis [49, 50], and of the monocytic regulators PU.1 and MAFB at the latest transition [53], consistent with differentiation hierarchies in primary AML [48]. In normal hematopoiesis, lineage-defining TFs such as GATA1, MEF2C, KLF1 and IRF8 increased within their respective lineages, with predicted targets consistent with their established roles [69, 60, 55, 58]. These results nominate candidate regulators of differentiation transitions, whose mechanistic roles will require perturbation and binding experiments to establish.

Several limitations provide directions for future work. Directionality relies on the assumptions that the least-differentiated state has the broadest chromatin accessibility, that accessibility precedes expression, and that progression is directed away from the origin. The chromatin-breadth assumption was reversed for AML and may not hold when chromatin opens with progression; the forward-only construction cannot represent de-differentiation or cyclic dynamics. Because the modalities are unpaired, accessibility is transferred at pseudobulk resolution, limiting sensitivity to rare states. The GRNs model TF contributions additively and restrict candidate edges to promoter-proximal motif matches, missing cooperative, distal and indirect regulation. Extending peak–gene links to distal enhancers, testing predicted regulators with perturbation screens, and applying COMET to tumor evolution and therapy response could establish it as a general framework for connecting chromatin dynamics, gene regulation and cell-fate transitions.

## 4 Methods

### 4.1 Overview and notation

COMET takes scRNA-seq and scATAC-seq profiles from the same biological system and produces three outputs: a gene regulatory network (GRN) for each RNA cell, a directional field in gene-expression space, and a pseudotime. The two modalities do not need to be paired. The overall pipeline consists of five steps. First, we embed the RNA cells in a low-dimensional state space and transfer chromatin accessibility information onto them. We then learn a cell-specific GRN for each RNA cell using a masked reconstruction objective. In parallel, we use chromatin accessibility to identify an origin and terminal cells, compute a graph-based commitment score that captures each cell’s relative progression toward terminal states, and combine this score with a local chromatin-derived signal to construct an initial directional field. Next, we use each cell’s GRN to adjust the direction of this field by a bounded angle. Finally, we integrate the resulting field to obtain a pseudotime. Cell-type annotations are not used during inference; they are reserved for evaluation and biological interpretation.

Throughout, *N* is the number of RNA cells, *G* the number of modeled genes, and *T* the number of transcription factors (TFs), whose encoding genes are among the *G* genes. **X** *∈* ℝ^*N*×*G*^ is the log-normalized expression matrix with rows **x**_*i*_, and **Z** has rows **z**_*i*_, the low-dimensional state of cell *i*. **A** *∈* [0, 1]^*N*×*G*^ is the per-cell accessibility matrix, **M** *∈* {0, 1}^*G*×*T*^ is a TF–target motif prior, and **W**^(*i*)^ *∈* ℝ^*G*×*T*^ is the signed TF–target network of cell *i* (rows: target genes; columns: TFs). We define **A, M** and **W**^(*i*)^ below.

### 4.2 Datasets and preprocessing

We analyzed five datasets using publicly available processed count matrices without further cell or gene filtering, except where noted:

– Mouse myeloid progenitors from Paul et al. [30] (2,671 RNA cells).
– Mouse hematopoietic stem and progenitor cells (HSPCs) from Nestorowa et al. [44] (1,654 cells passing the original quality control), paired with the mouse sci-ATAC-seq atlas [46]. We restricted this atlas to the 40,623 peaks in the CellOracle mouse base GRN. The Paul and Nestorowa datasets use the same ATAC inputs and regulatory prior.
– Human CD34^+^ hematopoiesis from Velten et al. [45], paired with human CD34^+^ scATAC-seq [47]. **–** Mouse hair follicle differentiation profiled by SHARE-seq [14], which measures RNA and accessibility jointly. We retained the TAC-1, TAC-2, IRS, hair shaft, and medulla populations (7,197 cells).
– An AML patient sample (08H089) from the dataset described in [29]. We subsampled the RNA data to 5,000 cells, stratified by annotated stage, and restricted the ATAC cells and regulatory inputs to this patient.

In every case except SHARE-seq, the RNA and ATAC cells come from different experiments, so no cell-to-cell correspondence is available.

RNA counts are normalized to 10,000 counts per cell and log-transformed, and we retain the 3,000 most variable genes. The modeled genes comprise genes among these 3,000 that are linked to at least one ATAC peak, together with TF genes included in the regulatory prior. This gives *G* = 1,850–3,198 modeled genes, depending on the dataset. We use Decipher [29] to obtain the cell-state representation **Z** and a two-dimensional embedding for visualization. Decipher preserves the global geometry of diverging trajectories, making it suitable for representing cell-state progression. Other representations that resolve cell-state structure, such as PCA, could also be used. All neighborhood graphs and clustering in COMET are computed in **Z**. The gene-expression PCA graph used later serves only as an evaluation space and is not used during inference.

### 4.3 Transferring chromatin accessibility to RNA cells

Because the RNA and ATAC measurements are unpaired, we transfer accessibility profiles between transcriptional states rather than matching individual cells. We first construct a gene-activity profile for each ATAC cell by summing peak counts over the peaks linked to each gene, normalizing the resulting profile to sum to one, and applying a log transformation. We then partition the RNA cells into *n*_*c*_ = 40 *k*-means clusters in **Z**. For each cluster, we compute the cosine similarity between its mean RNA expression profile and the gene-activity profiles of all ATAC cells, and average the *k*_*a*_ = 8 profiles with the highest similarity. This matching is non-exclusive, allowing an ATAC cell to contribute to multiple RNA clusters. We assign the resulting averaged profile to each RNA cell in the corresponding cluster, min–max scale each gene to [0, 1], and smooth the resulting scores over each cell’s *k* = 15 nearest neighbors in **Z**. This yields the accessibility matrix **A**.

The entry *A*_*ig*_ represents a gene-level accessibility score for the regulatory regions linked to gene *g* in the transcriptional state of RNA cell *i*. Because accessibility is transferred between states, rather than measured in the RNA cell itself, these scores are neither paired measurements nor calibrated probabilities of locus accessibility. Pooling ATAC profiles reduces the sparsity of individual-cell measurements and provides a more stable basis for matching transcriptional and chromatin states. We compute similarities using unstandardized profiles to retain differences in the distribution of accessibility across genes, which are used by the origin prior described below. For the paired SHARE-seq data, we instead average the ATAC profiles of the cells within each RNA cluster, and use a larger smoothing neighborhood to account for the sparsity of these data. The resulting matrix **A** is used both by the GRN model and in the chromatin-lead computation.

### 4.4 Cell-specific gene regulatory networks

#### Motif prior

We use a binary motif prior **M** to restrict the candidate TF–target interactions in the GRN. Specifically, *M*_*gt*_ = 1 if at least one peak linked to gene *g* based on transcription-start-site proximity contains a motif for TF *t*, and *M*_*gt*_ = 0 otherwise. The prior is constructed once per dataset using the ATAC peak set included in that analysis.

#### Model

We parameterize each cell-specific network as the sum of a shared base network and a weighted combination of *D* residual modules:

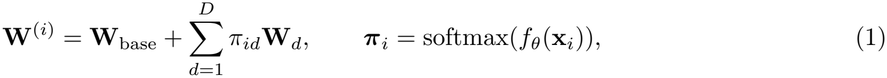

where *f*_*θ*_ is a neural network that maps the expression profile of cell *i* to its module weights ***π***_*i*_, which sum to one. The base network represents regulatory interactions shared across cells, while the residual modules capture variation in these interactions across cell states. Each component is masked by the motif prior and constrained to have bounded coefficients: 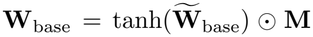 and 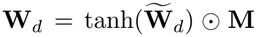, where 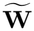 denotes the corresponding unconstrained learned parameters. Thus, each base and module coefficient lies in (−1, 1), and the effective coefficients of **W**^(*i*)^ lie in (−2, 2) because the module weights sum to one. The modules provide a low-dimensional parameterization of variation across cell-specific networks; they do not constrain each *G* × *T* network to have rank *D*, and their individual biological interpretations are not necessarily unique. We use *D* = 4.

#### Initializing the modules from cell-state geometry

We initialize the module assignments using the geometry of the cell-state space. Specifically, we select *D* archetypes 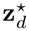 using furthest-point sampling in **Z** and assign each cell soft membership weights based on its distance to these archetypes. Letting 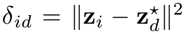, we define the geometric soft targets as

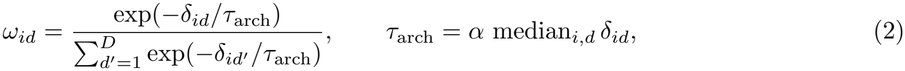

with *α* = 0.5. (The temperature *τ*_arch_ is unrelated to the pseudotime *τ* defined later.) Cells close to an archetype receive a higher weight for that archetype, whereas cells between archetypes receive more distributed assignments. We use these assignments to initialize the modules from expression contrasts between cells, and warm-start the encoder for 40 epochs (Adam, learning rate 10^−3^) by minimizing KL(***ω***_*i*_*∥****π***_*i*_). The encoder is a multilayer perceptron (*G* → 128 → 64 → *D*), with layer normalization after the first layer and GELU activations.

#### Learning the networks by masked reconstruction

We learn the cell-specific networks by predicting gene expression from TF expression. Let 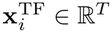 denote the expression of the TF genes in cell *i*, standardized across cells, and let *g*(*t*) denote the gene encoding TF *t*. During training, we independently sample a binary mask *m*_*ig*_ ~ Bern(*p*_mask_) for each cell and gene, with *p*_mask_ = 0.4. Genes selected by the mask are set to zero in the expression profile supplied to the encoder. The corresponding TF inputs are also masked, so that 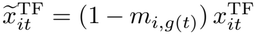. The resulting network predicts gene expression as 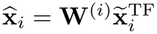. We evaluate reconstruction error only for masked genes:

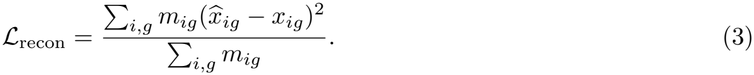

By masking a gene in both the encoder input and the TF input, we prevent its expression from contributing either to the mixing weights used to construct its network or directly to its own prediction when it encodes a TF. Its expression must therefore be predicted from the remaining TF inputs. Masking is used only during training.

#### Regularization and training objective

Reconstruction alone does not encourage sparse networks or account for chromatin accessibility. We therefore introduce three regularization terms: a sparsity penalty on the network weights, an accessibility penalty that favors edges to accessible target genes, and an anchoring penalty that keeps the learned module assignments close to their geometric initialization. These terms are defined as

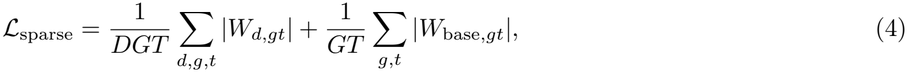

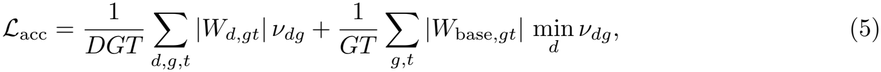

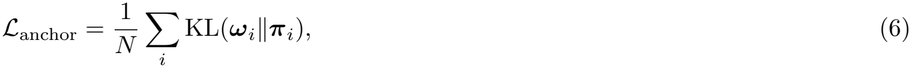

where 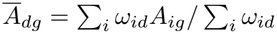 is the weighted mean accessibility of gene *g* among cells assigned to module *d*, and 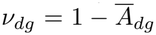. Before computing *ν*_*dg*_, we jointly min–max rescale 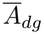 across all (*d, g*) to [0, 1]. The accessibility penalty therefore assigns a larger cost to edges targeting genes with lower accessibility in the corresponding module. For the shared base network, the multiplier is min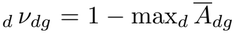, so an edge is penalized according to the module in which its target is most accessible, rather than requiring the target to be accessible across all modules. The anchoring term penalizes deviations of the learned mixing weights from the geometric soft targets. The full training objective is

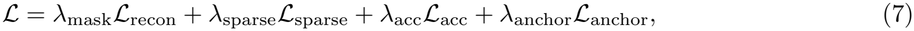

with all parameters ( 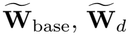 and *θ*) optimized jointly.

#### Training details

Training proceeds in two phases of 40 epochs each. The loss weights (*λ*_sparse_, *λ*_acc_, *λ*_anchor_) are set to (5 × 10^−3^, 0.1, 1) in the first phase and (5 × 10^−3^, 0.1, 0.5) in the second, with *λ*_mask_ = 2 and 1, respectively. We further decay the anchoring weight over the course of training by multiplying *λ*_anchor_ by max(0.2, 1 − 0.8*e/*80) at epoch *e*, gradually reducing the influence of the geometric initialization. We optimize all parameters using AdamW with an initial learning rate of 5 × 10^−4^, cosine decay to 10^−5^, batch size 512, and gradient-norm clipping at 1. We sample at most 2,048 cells per epoch in the first phase and 16,384 in the second. All main analyses use random seed 42.

### 4.5 Chromatin-potency prior and boundary cells

We use chromatin accessibility to orient the trajectory by identifying an origin and a set of terminal cells. This relies on the assumption that less-committed cells tend to exhibit broader and more evenly distributed accessibility across genes than cells in more differentiated states.

#### Chromatin-potency score

We first repeat the accessibility transfer using a finer partition of 120 RNA clusters, yielding the matrix **A**^(120)^. For each cell, we normalize its accessibility profile to sum to one, 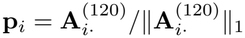, and calculate two complementary measures of its accessibility distribution. The first is the Shannon entropy *H*_*i*_, which measures how evenly accessibility is distributed across genes within a cell. The second is the relative breadth *β*_*i*_, defined as the fraction of genes for which a cell’s accessibility exceeds the corresponding gene’s median across cells:

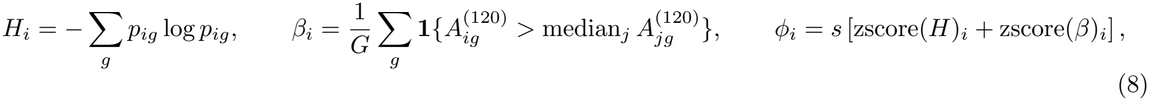

where 0 log 0 = 0 and both quantities are standardized across RNA cells before being combined. Entropy captures the evenness of accessibility within each cell, while breadth captures how widely a cell exceeds the typical accessibility level across genes. Combining the two provides a score that accounts for both properties of the accessibility profile. Neither measure reflects absolute chromatin openness; both describe the distribution of accessibility across genes. The sign *s* determines the orientation of the prior. By default, *s* = +1, which encodes the assumption that cells with higher entropy and breadth should serve as the origin. The sign can be switched to *s* = −1 in cases where this assumption should be reversed.

#### Consensus origin and terminal sets

To reduce sensitivity to individual cells with extreme *ϕ*_*i*_, we identify the origin through repeated clustering and consensus selection. We first construct a symmetrized 15-nearest-neighbor graph in **Z** and use its shortest-path distances as geodesic distances between cells. We then repeat the following procedure for each cluster count *K*_*c*_ *∈* {3, …, 10} and each of 10 random seeds. We run *k*-means in **Z** (with 10 initializations), identify the cluster with the highest median *ϕ*, and find its most central cell, defined as the cell nearest the cluster mean. The round(0.05*N*) cells closest to this representative cell in geodesic distance are selected as origin candidates for that run. The cells selected most frequently across the 80 runs form the origin set ℛ.

We identify terminal cells from those with *ϕ* below its 40th percentile and geodesic distance from the origin above its 75th percentile. We apply the same clustering and repeated-selection procedure to these candidates, and the ⌊0.06*N* ⌋ cells selected most frequently form the terminal set *T*. Because terminal candidates are selected based on their distance from the origin rather than by assigning a fixed number of terminal clusters, this procedure does not fix the number of branches.

### 4.6 Cell-fate commitment score

Given the origin and terminal sets ℛ and *T*, we compute a commitment score *q*_*i*_ *∈* [0, 1] for each cell, corresponding to the committor from transition-path theory [28, 72]. Using the graph defined above, we assign Gaussian affinities to neighboring cells:

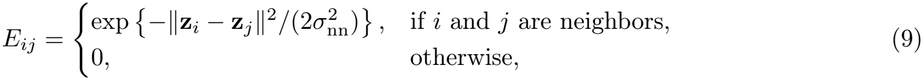

where *σ*_nn_ is the median Euclidean length of the graph edges. The committor is defined by fixing its values on the origin and terminal sets and requiring it to be harmonic at all other cells:

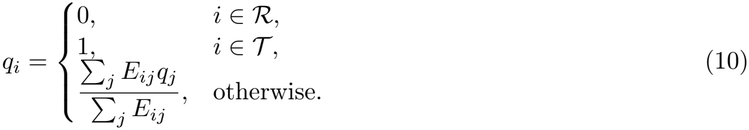

Equivalently, *q*_*i*_ is the probability that a random walk starting at cell *i* reaches a terminal cell before reaching an origin cell. Thus, *q*_*i*_ provides a graph-based measure of commitment along the inferred trajectory; it is not a measured probability of differentiation.

To compute the committor, we define the degree matrix **S** = diag(**E1**) and graph Laplacian **L** = **S** − **E**. Let ℐ denote the interior cells and ℬ = ℛ *∪ T* the boundary cells. The harmonicity condition in Eq. 10 then gives the sparse linear system

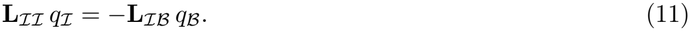

The solution is unique provided every connected component containing interior cells also contains at least one boundary cell. Components containing only origin cells have *q* ≡ 0, while those containing only terminal cells have *q* ≡ 1. The committor is used to anchor the initial directional field described below and is distinct from the final pseudotime.

### 4.7 Chromatin lead

In regions where the committor changes little between neighboring cells, its local gradient provides a weak directional signal. We therefore introduce a second signal motivated by chromatin priming: accessibility at lineage-associated loci can change before the expression of the linked genes. We quantify this signal by measuring how much a gene’s accessibility exceeds the level expected from its current expression, which we call the chromatin lead.

#### Per-gene lead

Let Ã_*ig*_ and 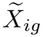 denote gene-wise standardized accessibility and expression, respectively, after matching their resolution and smoothing. Specifically, expression is pseudo-bulked, scaled, and smoothed using the same procedure as accessibility; both modalities are then averaged over each cell’s 15 nearest neighbors in **Z** (45 for SHARE-seq). We define the lead for gene *g* in cell *i* as

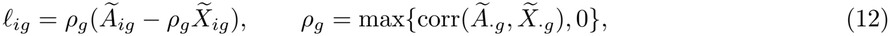

where the correlation is computed across cells. For genes with positive accessibility–expression correlation, the quantity in parentheses is the residual from regressing standardized accessibility on standardized expression; multiplying by *ρ*_*g*_ weights this residual by the strength of the association. Genes with nonpositive correlation have *ρ*_*g*_ = 0 and therefore contribute no lead. This score is a candidate signal of chromatin priming, not a measured temporal lag: transferred accessibility and cross-sectional expression data alone cannot establish that accessibility changes first.

#### From per-gene lead to a direction

The per-gene scores define a vector ***ℓ***_*i*_ *∈* ℝ^*G*^ for each cell. We convert this vector into a local direction in expression space in three steps. Let **y**_*i*_ denote the standardized expression profile of cell *i*, and let 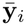 denote its neighbor-averaged profile. First, we restrict the lead to directions represented by local expression variation. Let **J**_*i*_ contain the expression differences 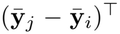 for the 30 nearest neighbors *j* of cell *i* in **Z**. We compute the ridge-regularized projection

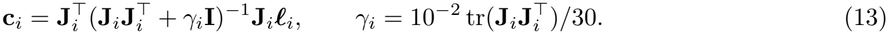

This step restricts the lead to directions supported by local expression variation, rather than allowing arbitrary directions in gene-expression space.

Second, we remove any component pointing toward the origin. Let **ô**_*i*_ be the unit direction in expression space along which geodesic distance from the origin increases. We retain the component of **c**_*i*_ that is tangential to or points away from the origin:

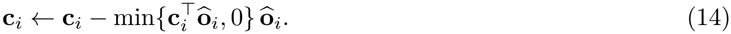

Finally, we average the processed vectors over the 30 nearest neighbors to obtain **ĉ**_*i*_. Only its direction is used in the directional field below. Although the second step removes inward-pointing components, the subsequent neighborhood averaging does not necessarily preserve this constraint for every cell.

### 4.8 Initial directional field

We combine the committor and chromatin signals to construct an initial directional field in expression space. The committor provides a local direction of increasing commitment:

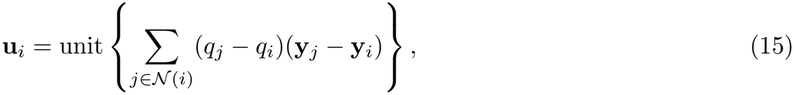

where *N* (*i*) denotes the 15 graph neighbors of cell *i* and unit(**v**) = **v***/∥***v***∥*. We then smooth these directions over 30 neighbors to obtain *ū*_*i*_. For cells where the committor is locally constant and the direction in Eq. 15 is therefore undefined, we use the mean direction of neighboring cells for which it is defined. This provides a local directional estimate, rather than an exact gradient under a specified metric on the manifold.

We blend the committor and chromatin directions using a cell-specific weight:

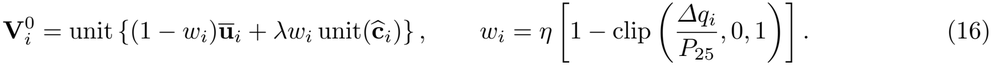

Here, *Δq*_*i*_ is the range of committor values among cell *i* and its 15 nearest neighbors, and *P*_25_ is the 25th percentile of *Δq*_*i*_ across cells. The function clip(*x*, 0, 1) truncates its argument to the interval [0, 1], and *λ* = 2 controls the relative contribution of the chromatin direction. The dataset-level gate *η* determines whether the chromatin signal is used at all. We set *η* = 1 if the median across genes of corr 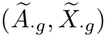 is at least *ρ*_min_ = 0.1, and *η* = 0 otherwise.

When the gate is open, *w*_*i*_ is positive only for cells whose local committor range is below the 25th percentile. Thus, the chromatin lead contributes primarily in regions where the committor provides little directional information. The gate was closed for SHARE-seq and AML, so their initial fields use only the committor direction. The resulting field represents an inferred displacement in expression space, not a kinetic rate.

### 4.9 GRN-informed directional tilt

The initial field **V**^0^ is constructed independently of the GRNs. We now use each cell’s inferred regulatory network to adjust this field toward directions that its own regulators can explain.

#### Regulon representation

Let *F* denote the set of TFs detected in at least 5% of cells. Before combining the network components, we prune each component separately, retaining only the 10% of its nonzero coefficients with the largest absolute values in **W**_base_ and in each **W**_*d*_. We then construct a signed regulon matrix **B**_*i*_ *∈* ℝ^*G*×|*F*|^ from the resulting cell-specific network **W**^(*i*)^. We exclude self-edges and rescale the coefficients to standardized expression units:

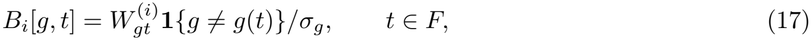

where *σ*_*g*_ is the standard deviation of the log-normalized expression of gene *g*, floored at the median standard deviation across genes. Each column of **B**_*i*_ therefore represents the direction in standardized expression space associated with a unit increase in the corresponding TF’s activity. The TF inputs were standardized across cells during network training. These coefficients describe the fitted reconstruction model, not experimentally established causal responses.

#### Projecting the field onto regulons

For each cell, we use ridge regression to find the combination of its regulons that best approximates the initial direction:

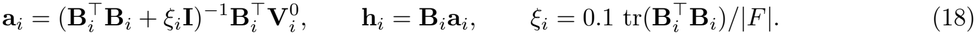

The coefficients **a**_*i*_ quantify the association of each regulon with the inferred direction; they should not be interpreted as temporal TF activities. The vector **h**_*i*_ is the component of the initial direction reconstructed from the cell’s regulons. We also retain the regularized reconstruction score

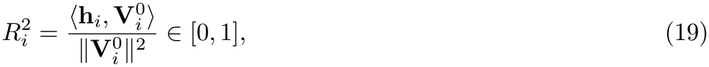

which measures the improvement in the penalized objective 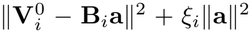 relative to the zero-coefficient solution **a** = **0**. It is therefore not an ordinary explained-variance measure. Both **a**_*i*_ and 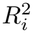 are retained as regulatory readouts.

#### Bounded tilt

We process **h**_*i*_ using the same steps applied to the chromatin-lead direction: tangent projection as in Eq. 13, removal of components opposing 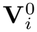, and averaging over 30 neighbors. This produces a unit direction ĥ_*i*_. We also quantify the local agreement among the processed regulatory directions. For vectors **c**_*j*_ in the neighborhood *N* (*i*), we define their coherence as

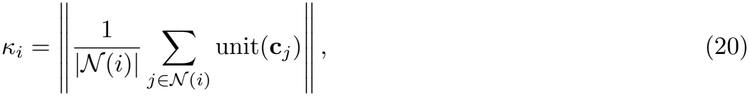

which equals 1 when all directions agree. We set 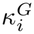 to the square of this quantity for the processed regulatory vectors. The final field is

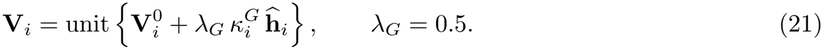

Thus, the regulatory contribution is attenuated when neighboring directions disagree and vanishes when their coherence is zero. Its effect on the final direction is also bounded:

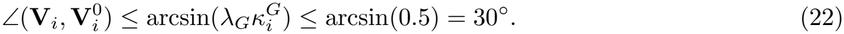

To see this, let 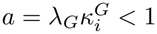 1 and 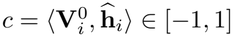 1]. The cosine of the angle between **V**_*i*_ and 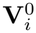 is

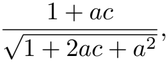

which is minimized at *c* = −*a*, where it equals 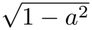. The bound allows *c* to be negative because the processing steps after the ridge fit need not preserve the nonnegative alignment between **h**_*i*_ and 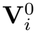. Coherence measures agreement among neighboring directions; it is not a calibrated measure of confidence.

### 4.10 Pseudotime and visualization

We obtain pseudotime by converting the final directional field into transitions between neighboring cells and fitting a scalar potential to the resulting flow. We follow the velocity-graph construction of scVelo [8], using its default settings. On a 30-nearest-neighbor graph in **Z**, let *c*_*ij*_ denote the cosine similarity between the field **V**_*i*_ and the expression displacement **y**_*j*_ − **y**_*i*_. We assign transition weights according to *Θ*_*ij*_ *∝* exp(10 *c*_*ij*_) for neighbors with positive cosine, together with self-transitions. For pairs with positive transition weights in both directions, we define the normalized net flow

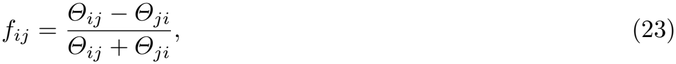

and denote the resulting set of edges by ℰ.

We then fit a scalar potential 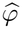 whose pairwise differences approximate these net flows, and rescale the fitted values to obtain pseudotime:

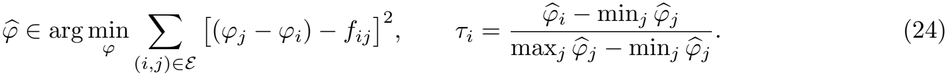

Lower values of *τ* correspond to earlier states and higher values to later states. For a connected graph, the fitted potential is defined up to an additive constant, which does not affect the min–max normalization. In a disconnected graph, each component has its own additive offset, so global normalization does not determine the relative placement of cells across components. Moreover, when the flow contains cycles, no scalar potential may reproduce all edgewise flows exactly; the least-squares solution instead provides their best approximation. The resulting pseudotime inherits its orientation from the chromatin-based origin used to construct the initial field, so no additional root selection is required. Throughout this work, COMET pseudotime refers to this final *τ*; the committor *q* is used only in constructing **V**^0^.

For visualization, we project both the initial and final fields onto the two-dimensional embedding using the same cosine-based transition construction. In this case, we also apply scVelo’s drift correction, which prevents cells with directionally uninformative fields from being systematically pulled toward dense regions.

### 4.11 Benchmarking trajectories

#### Reference and metrics

We evaluate inferred trajectories against annotated cell states, which define reference ancestor–descendant relationships but are never provided to COMET during inference. Let *S* denote the set of annotated state pairs (*a, b*) for which *b* is a descendant of *a*, and let *C*_*a*_ denote the cells belonging to state *a*. For a pseudotime *t*, we measure ordering accuracy as

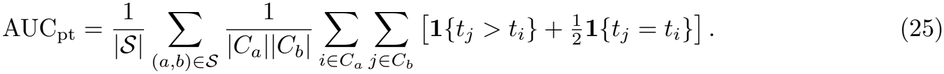

This metric gives equal weight to each ancestor–descendant state pair and assigns half credit to ties. A perfect ordering scores 1, while a random ordering has an expected score of 0.5.

To evaluate direction, we measure whether multistep transport on a neighborhood graph preferentially moves cells toward annotated descendants rather than ancestors. Let *v*_*i*_ denote a method’s inferred direction for cell *i*, and let *x*_*i*_ denote its gene-wise standardized expression profile, expressed in the same units as *v*_*i*_. For each cell, we construct forward and reversed transition probabilities over its 30 nearest neighbors:

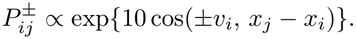

We mix each transition matrix with a uniform-neighbor matrix *U* to obtain the row-stochastic matrices

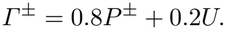

Let *c*_*i*_ denote the annotated state of cell *i*, and define

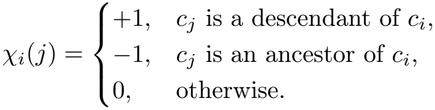

After *m* = 30 transition steps, we calculate the directional score for each cell as

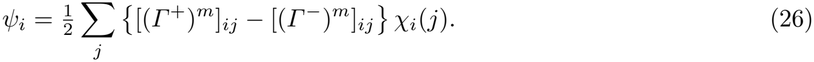

This score contrasts the transport produced by the inferred direction with that produced by its reversal, rewarding transport toward descendants and penalizing transport toward ancestors. We first average *ψ*_*i*_ within each non-terminal annotated source state and then average across states, giving each state equal weight. A score of zero indicates no net directional preference, while negative values indicate transport toward ancestors.

We evaluate this metric on two neighborhood graphs, each constructed using 30 nearest neighbors: one in the Decipher latent space and one in gene-expression PCA space. The latter is computed from 30 principal components of gene-wise standardized expression and is independent of COMET.

#### Comparators

We compare COMET with scKINETICS [68] and an RNA-velocity-based CellRank configuration [8, 10, 64]. For each comparator family, we report the pseudotime variant with the highest AUC_pt_ on each dataset.

For scKINETICS, we evaluate two variants: the scalar potential of its transition matrix, computed using the same procedure as for COMET, and the least-squares potential obtained from its velocity projected onto the two-dimensional Decipher embedding. We provide annotated cell types as the cluster basis for scKINETICS, as required by its design.

The RNA-velocity comparison uses shared scVelo preprocessing: genes with at least 20 shared counts, 2,000 highly variable genes, 30 principal components, and 30 neighbors. We evaluate three variants: scVelo stochastic-velocity pseudotime, scVelo dynamical latent time, and CellRank with a kernel combining velocity (weight 0.8) and connectivity (weight 0.2), GPCCA macrostates, and diffusion pseudotime initialized from the inferred initial state. Because this RNA-velocity configuration requires spliced and unspliced counts, we evaluate it only on datasets for which these counts are available. All metrics are computed on the cells covered by every method, with 95% bootstrap intervals over cells.

### 4.12 Benchmarking origin placement

We compared the origin identified by COMET with that identified by CytoTRACE 2 [65] (cytotrace2-py 1.1.0.4, default settings, applied to raw counts across all genes). For CytoTRACE 2, we defined the origin as the set of cells with the highest potency scores, matching the size of COMET’s origin set. We used the centroids of the annotated root states as reference locations. For each method, we calculated the median distance from its origin cells to their nearest reference centroid and normalized this value by the median distance across all cells. Thus, a score near one indicates performance comparable to selecting a random set of cells. Distances were computed in three spaces: the two-dimensional Decipher embedding, the 10-dimensional Decipher latent space, and a 30-dimensional gene-expression PCA space.

### 4.13 Benchmarking the shared network

We evaluated COMET’s shared network **W**_base_ using the BEELINE benchmark [43] on the erythroid, granulocyte–monocyte, and lymphoid subsets of the Nestorowa dataset [44]. Within each subset, we retained the 500 or 1,000 most variable genes and evaluated predicted edges against three reference networks: lineage-matched ChIP-seq, non-specific ChIP-seq, and STRING [61]. We compared COMET with CellOracle [22] and pySCENIC [20]. For COMET and CellOracle, we used scATAC-seq data from the bone marrow portion of the mouse sci-ATAC-seq atlas [46]. Performance is reported as the AUPRC ratio, defined as average precision (AP) divided by the AP of a random predictor. This benchmark evaluates only the shared network component; cell-specific networks are not evaluated because cell-specific ground-truth networks are unavailable.

### 4.14 Downstream regulatory analyses

The following analyses use cell-type annotations and are performed only after trajectory and GRN inference. They identify candidate regulatory associations but do not establish causal roles.

#### Mouse myeloid progenitors

We visualized selected Gata1 and Sfpi1 (PU.1) TF–target weights 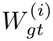 across cells. To examine maturation within the erythroid lineage, we ordered cells by diffusion pseudotime (DPT) [4], which is independent of COMET’s pseudotime *τ*.

#### Regulatory rewiring

We ordered cells by *τ* and grouped them into bins to quantify changes in the inferred networks between adjacent intervals. For AML, we excluded the small erythroid side branch and divided the remaining cells into 40 equal-sized bins along *τ*. Let 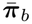 denote the mean mixing weights in bin *b*, and let 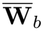 denote the corresponding mean network. Rewiring between adjacent bins is measured by

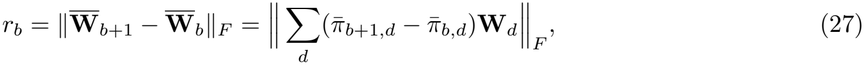

with 95% intervals estimated from 200 bootstrap resamples of cells within each bin. At the transitions examined, we ranked expressed TFs by their standardized expression changes between adjacent bins. Specifically, we Gaussian-smoothed the bin-wise mean expression profiles (*σ* = 1 bin), calculated their differences between adjacent bins, and divided each TF’s change by its standard deviation across cells. This ranking was performed independently of prior knowledge of AML regulators. We display *MEIS1* and *HOXA10* alongside the ranked TFs.

#### Lineage regulators in normal hematopoiesis

For each lineage *L*, with terminal state *c*_*L*_, we scored each expressed TF *t* by

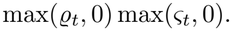

Here, *ϱ*_*t*_ is the Spearman correlation between TF expression and *τ* among cells in lineage *L*, while

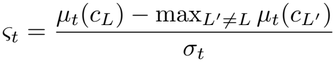

measures the specificity of TF expression to the lineage’s terminal state. In this expression, *µ*_*t*_(*c*) is the mean expression of TF *t* in state *c*, and *σ*_*t*_ is its standard deviation across all cells.

To rank TF–target edges, we ordered cells within each lineage by *τ* and defined the first and last quartiles as the early and late groups. Let 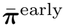 and 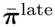 denote the mean mixing weights in these groups. We calculated the change in the network along lineage *L* as

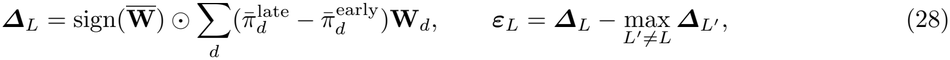

where 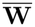 is the network evaluated at the population-mean mixing weights. The score ***ε***_*L*_ therefore identifies edges whose changes are stronger along lineage *L* than along the other lineages. We retained edges satisfying *Δ*_*L*_ *>* 0 and *ε*_*L*_ *>* 0, with TFs detected in at least 10% of late cells and target genes detected in at least 5% of cells.

### 4.15 Implementation and code availability

COMET is implemented in Python using PyTorch (2.8), Scanpy (1.11), and scVelo (0.3.3). The committor is computed by solving a sparse linear system, and trajectory inference requires no learned parameters beyond those of the GRN model. The remaining pipeline uses the fixed settings described above. Dataset-specific choices are limited to the origin-prior sign (*s* = −1 for AML), a larger ATAC smoothing neighborhood for SHARE-seq, and the coupling gate, which is determined automatically from the data.

COMET runs on CPU only. On a 40-vCPU Intel Xeon (2.2 GHz) machine with 294 GB of RAM, a complete run—including data loading, trajectory inference, GRN training, and regulatory tilt—took 3.5–10 minutes per dataset (1,035–7,197 cells) and used at most 10 GB of memory. Comparator methods used scVelo 0.3.4, CellRank 2.0.7, and scKINETICS. Code is available at https://github.com/azizilab/COMET.

## 5 Acknowledgment

We thank Joy Linyue Fan, Claire Ming-Yi He and Collin Cademartori, whose course project inspired the modeling ideas underlying COMET. We thank Dr. Catherine J. Wu and Dr. Marwan Kwok, whose collaborative project motivated the computational problem addressed in this work. E.C. was supported by the Irving Institute for Cancer Dynamics (IICD) Summer Research Program at Columbia University.

L.S. is supported by a National Institutes of Health (NIH) NCI Genome and Epigenome Integrity in Cancer (GEIC) T32 postdoctoral fellowship (GG016982). E.A. is supported by NIH NHGRI R01HG012875 and grant number 2022-253560 from the Chan Zuckerberg Initiative DAF, a donor-advised fund of Silicon Valley Community Foundation.

## 6 Conflict of Interest

The authors declare no competing interests.

## A Supplementary Figures

**Fig. S1.**
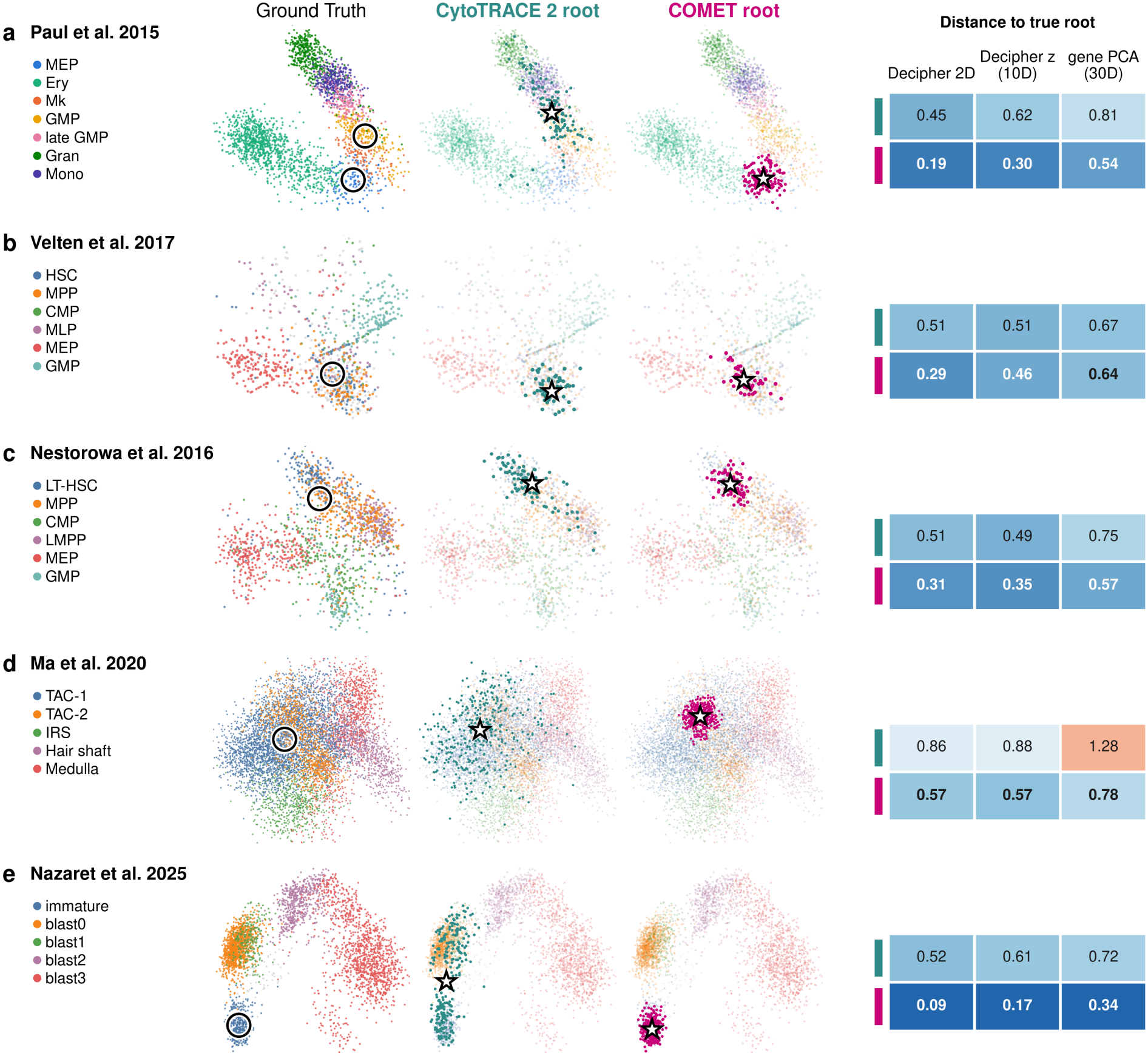
COMET root placement outperforms CytoTRACE 2 across five single-cell datasets. Rows: **a**, mouse myeloid progenitors (true origin: GMP and MEP) [30]; **b**, human hematopoiesis (true origin: HSC) [45]; **c**, mouse HSPCs (true origin: LT-HSC) [44]; **d**, mouse hair follicle (SHARE-seq; true origin: TAC-1) [14]; and **e**, an AML patient sample (true origin: immature) [29]. Columns, left to right: ground truth cell annotations with true origin state(s) marked by black circles; root predicted by CytoTRACE 2 (star); root predicted by COMET (star); and distance from predicted root to true root. Benchmark scores (CytoTRACE 2 is teal; COMET is magenta) show distance evaluated in three latent/expression spaces: Decipher 2D, Decipher *z* (10D), and gene PCA (30D) (lower values indicate higher accuracy/closer proximity to true root).

**Fig. S2.**
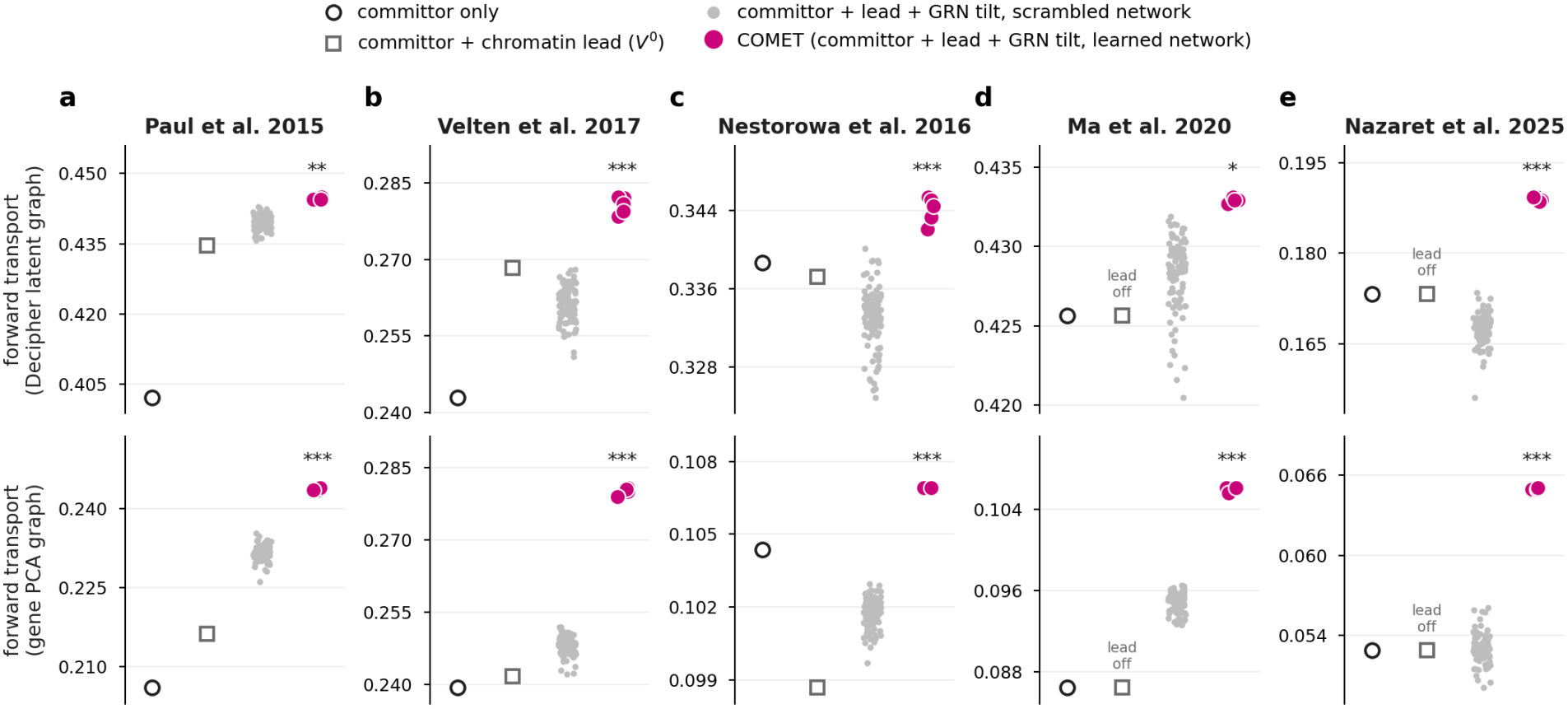
The GRN tilt improves directional consistency beyond the committor alone. Forward transport after *K* = 30 steps on the Decipher latent (top) and gene-expression PCA (bottom) graphs, for fields built up step by step: the committor direction alone (open circle); committor plus chromatin lead, *V*^0^ (open square; the lead is gated off for AML and the hair follicle, where *V*^0^ equals the committor direction); *V*^0^ tilted by 98 structure-matched scrambled networks (gray; 49 with edge weights permuted within each module’s support, 49 with target genes permuted jointly across modules); and COMET, *V*^0^ tilted by the learned network (magenta; five GRN training seeds). All fields are evaluated on the same cells. Every COMET seed exceeds every scrambled network in all panels; stars give Holm-adjusted one-sided *p*-values of a *z*-test of the reported run against the scrambled distribution (^*\**^*p <* 0.05,^*\*\**^*p <* 0.01, ^*\*\*\**^*p <* 0.001).

## Notes

### Competing Interest Statement

The authors have declared no competing interest.

### Summary of Updates

The author contribution footnotes were updated.

## References

1. Hanahan, D.: Hallmarks of cancer: new dimensions. Cancer Discovery 12(1), 31–46 (2022)

2. Trapnell, C., et al.: The dynamics and regulators of cell fate decisions revealed by single-cell genomics. Nature Biotechnology 32(4), 381–386 (2014)

3. Street, K., et al.: Slingshot: cell lineage and pseudotime inference for single-cell transcriptomics. BMC Genomics 19(1), 477 (2018)

4. Haghverdi, L., Büttner, M., Wolf, F.A., Buettner, F., Theis, F.J.: Diffusion pseudotime robustly reconstructs lineage branching. Nature Methods 13(10), 845–848 (2016)

5. Setty, M., Kiseliovas, V., Levine, J., Gayoso, A., Mazutis, L., Pe’er, D.: Characterization of cell fate probabilities in single-cell data with Palantir. Nature Biotechnology 37(4), 451–460 (2019)

6. Wolf, F.A., et al.: PAGA: graph abstraction reconciles trajectory inference in single-cell omics of disease and development. Genome Biology 20(1), 59 (2019)

7. La Manno, G., et al.: RNA velocity of single cells. Nature 560(7719), 494–498 (2018)

8. Bergen, V., Lange, M., Pe’er, D., Theis, F.J.: Generalizing RNA velocity to transient cell states through dynamical modeling. Nature Biotechnology 38(12), 1408–1414 (2020)

9. Qiu, X., et al.: Mapping transcriptomic vector fields of single cells. Cell 185(4), 690–711 (2022)

10. Lange, M., et al.: CellRank for directed single-cell fate mapping. Nature Methods 19(2), 159–170 (2022)

11. Bergen, V., Soldatov, R., Kharchenko, P.V., Theis, F.J.: RNA velocity—current challenges and future perspectives. Molecular Systems Biology 17(8), e10282 (2021)

12. Gulati, G.S., et al.: Single-cell transcriptional diversity is a hallmark of developmental potential. Science 367(6476), 405–411 (2020)

13. Schiebinger, G., et al.: Optimal-transport analysis of single-cell gene expression identifies developmental trajectories in reprogramming. Cell 176(4), 928–943 (2019)

14. Ma, S., et al.: Chromatin potential identified by shared single-cell profiling of RNA and chromatin. Cell 183(4), 1103–1116 (2020)

15. Li, C., Virgilio, M.C., Collins, K.L., Welch, J.D.: Multi-omic single-cell velocity models epigenome–transcriptome interactions and improves cell fate prediction. Nature Biotechnology 41(3), 387–398 (2023)

16. Hao, Y., et al.: Integrated analysis of multimodal single-cell data. Cell 184(13), 3573–3587 (2021)

17. Argelaguet, R., et al.: MOFA+: a statistical framework for comprehensive integration of multi-modal single-cell data. Genome Biology 21(1), 111 (2020)

18. Welch, J.D., et al.: Single-cell multi-omic integration compares and contrasts features of brain cell identity. Cell 177(7), 1873–1887 (2019)

19. Cao, Z.-J., Gao, G.: Multi-omics single-cell data integration and regulatory inference with graph-linked embedding. Nature Biotechnology 40(10), 1458–1466 (2022)

20. Aibar, S., et al.: SCENIC: single-cell regulatory network inference and clustering. Nature Methods 14(11), 1083–1086 (2017)

21. Moerman, T., et al.: GRNBoost2 and Arboreto: efficient and scalable inference of gene regulatory networks. Bioinformatics 35(12), 2159–2161 (2019)

22. Kamimoto, K., et al.: Dissecting cell identity via network inference and in silico gene perturbation. Nature 614(7949), 742–751 (2023)

23. González-Blas, C.B., et al.: SCENIC+: single-cell multiomic inference of enhancers and gene regulatory networks. Nature Methods 20(9), 1355–1367 (2023)

24. Fleck, J.S., Jansen, S.M.J., Wollny, D., Zenk, F., et al.: Inferring and perturbing cell fate regulomes in human brain organoids. Nature 621(7978), 365–372 (2023)

25. Kartha, V.K., et al.: Functional inference of gene regulation using single-cell multi-omics. Cell Genomics 2(9), 100166 (2022)

26. Zhang, X., et al.: Cell-specific gene regulatory network inference via kernel-weighted smoothing. Bioinformatics 39(6), btad324 (2023)

27. Zhang, S., Pyne, S., Pietrzak, S., Halberg, S., McCalla, S.G., Fotuhi Siahpirani, A., Sridharan, R., Roy, S.: Inference of cell type-specific gene regulatory networks on cell lineages from single cell omic datasets. Nature Communications 14(1), 3064 (2023)

28. E, W., Vanden-Eijnden, E.: Transition-path theory and path-finding algorithms for the study of rare events. Annual Review of Physical Chemistry 61, 391–420 (2010)

29. Nazaret, A., Fan, J.L., Lavallée, V.-P., et al.: Joint representation and visualization of derailed cell states with Decipher. Genome Biology 26(1), 219 (2025)

30. Paul, F., Arkin, Y., Giladi, A., et al.: Transcriptional heterogeneity and lineage commitment in myeloid progenitors. Cell 163(7), 1663–1677 (2015).

31. Lee, J., Krivega, I., Dale, R.K., Dean, A.: The LDB1 complex co-opts CTCF for erythroid lineage-specific longrange enhancer interactions. Cell Reports 19(12), 2490–2502 (2017).

32. Max-Audit, I., Eleouet, J.F., Romeo, P.H.: Transcriptional regulation of the pyruvate kinase erythroid-specific promoter. Journal of Biological Chemistry 268(8), 5431–5437 (1993).

33. McGowan, E.C., et al.: A bioinformatically initiated approach to evaluate GATA1 regulatory regions in samples with weak D, Del, or D-negative phenotypes despite normal RHD exons. Transfusion Medicine and Hemotherapy 51(4), 252–264 (2024).

34. Sturrock, A., Franklin, K.F., Hoidal, J.R.: Human proteinase-3 expression is regulated by PU.1 in conjunction with a cytidine-rich element. Journal of Biological Chemistry 271(50), 32392–32402 (1996).

35. Krysinska, H., et al.: A two-step, PU.1-dependent mechanism for developmentally regulated chromatin remodeling and transcription of the c-fms gene. Molecular and Cellular Biology 27(3), 878–887 (2007).

36. Weigelt, K., et al.: Dap12 expression in activated microglia from retinoschisin-deficient retina and its PU.1-dependent promoter regulation. Journal of Leukocyte Biology 82(6), 1564–1574 (2007).

37. Kim, Y.W., Kang, J., Kim, A.: Transcriptional activation of the PKLR gene by novel erythroid-specific regulatory elements. Biochimica et Biophysica Acta – Gene Regulatory Mechanisms 1868(4), 195116 (2025).

38. Wakabayashi, A., et al.: Insight into GATA1 transcriptional activity through interrogation of cis elements disrupted in human erythroid disorders. Proceedings of the National Academy of Sciences USA 113(16), 4434–4439 (2016).

39. Denomme, G.A., Wang, D., Matheson, K.A., Titolo, D.: The proximal cis-regulatory region of the RHD/RHCE promoter is 105 bp and contains a 55-bp core devoid of known binding motifs but necessary for transcription. Transfusion 49(7), 1361–1369 (2009).

40. Zhang, R., Wen, J., Tang, C., Jia, S., et al.: Identification of a novel variant (c.1-111A>G) located in GATA-1 motif of RHCE proximal promoter in two Chinese patients with the rare D– phenotype. Transfusion 65(4), 669–675 (2025).

41. Nuchprayoon, I., et al.: An enhancer located between the neutrophil elastase and proteinase 3 promoters is activated by Sp1 and an Ets factor. Journal of Biological Chemistry 274(2), 1085–1091 (1999).

42. Satoh, J., Asahina, N., Kitano, S., Kino, Y.: A comprehensive profile of ChIP-seq-based PU.1/Spi1 target genes in microglia. Gene Regulation and Systems Biology 8, 127–139 (2014).

43. Pratapa, A., Jalihal, A.P., Law, J.N., Bharadwaj, A., Murali, T.M.: Benchmarking algorithms for gene regulatory network inference from single-cell transcriptomic data. Nature Methods 17(2), 147–154 (2020).

44. Nestorowa, S., Hamey, F.K., Pijuan Sala, B., Diamanti, E., et al.: A single-cell resolution map of mouse hematopoietic stem and progenitor cell differentiation. Blood 128(8), e20–e31 (2016)

45. Velten, L., Haas, S.F., Raffel, S., Blaszkiewicz, S., et al.: Human haematopoietic stem cell lineage commitment is a continuous process. Nature Cell Biology 19(4), 271–281 (2017)

46. Cusanovich, D.A., Hill, A.J., Aghamirzaie, D., Daza, R.M., et al.: A single-cell atlas of in vivo mammalian chromatin accessibility. Cell 174(5), 1309–1324 (2018)

47. Satpathy, A.T., Granja, J.M., Yost, K.E., Qi, Y., et al.: Massively parallel single-cell chromatin landscapes of human immune cell development and intratumoral T cell exhaustion. Nature Biotechnology 37(8), 925–936 (2019)

48. van Galen, P., Hovestadt, V., Wadsworth, M.H., Hughes, T.K., et al.: Single-cell RNA-seq reveals AML hierarchies relevant to disease progression and immunity. Cell 176(6), 1265–1281 (2019)

49. Kroon, E., Krosl, J., Thorsteinsdottir, U., Baban, S., et al.: Hoxa9 transforms primary bone marrow cells through specific collaboration with Meis1a but not Pbx1b. EMBO Journal 17(13), 3714–3725 (1998)

50. Li, Z., Zhang, Z., Li, Y., Arnovitz, S., et al.: PBX3 is an important cofactor of HOXA9 in leukemogenesis. Blood 121(8), 1422–1431 (2013)

51. Collins, C.T., Hess, J.L.: Role of HOXA9 in leukemia: dysregulation, cofactors and essential targets. Oncogene 35(9), 1090–1098 (2016)

52. Zhang, D.E., Zhang, P., Wang, N.D., Hetherington, C.J., et al.: Absence of granulocyte colony-stimulating factor signaling and neutrophil development in CCAAT enhancer binding protein α-deficient mice. PNAS 94(2), 569–574 (1997)

53. Kelly, L.M., Englmeier, U., Lafon, I., Sieweke, M.H., et al.: MafB is an inducer of monocytic differentiation. EMBO Journal 19(9), 1987–1997 (2000)

54. Hock, H., Hamblen, M.J., Rooke, H.M., Traver, D., et al.: Intrinsic requirement for zinc finger transcription factor Gfi-1 in neutrophil differentiation. Immunity 18(1), 109–120 (2003)

55. Miller, I.J., Bieker, J.J.: A novel, erythroid cell-specific murine transcription factor that binds to the CACCC element and is related to the Krüppel family of nuclear proteins. Molecular and Cellular Biology 13(5), 2776–2786 (1993)

56. Tallack, M.R., Magor, G.W., Dartigues, B., Sun, L., et al.: Novel roles for KLF1 in erythropoiesis revealed by mRNA-seq. Genome Research 22(12), 2385–2398 (2012)

57. Yamanaka, R., Barlow, C., Lekstrom-Himes, J., Castilla, L.H., et al.: Impaired granulopoiesis, myelodysplasia, and early lethality in CCAAT/enhancer binding protein ε-deficient mice. PNAS 94(24), 13187–13192 (1997)

58. Kurotaki, D., Osato, N., Nishiyama, A., Yamamoto, M., et al.: Essential role of the IRF8-KLF4 transcription factor cascade in murine monocyte differentiation. Blood 121(10), 1839–1849 (2013)

59. Rekhtman, N., Radparvar, F., Evans, T., Skoultchi, A.I.: Direct interaction of hematopoietic transcription factors PU.1 and GATA-1: functional antagonism in erythroid cells. Genes & Development 13(11), 1398–1411 (1999)

60. Stehling-Sun, S., Dade, J., Nutt, S.L., DeKoter, R.P., et al.: Regulation of lymphoid versus myeloid fate ‘choice’ by the transcription factor Mef2c. Nature Immunology 10(3), 289–296 (2009)

61. Szklarczyk, D., Gable, A.L., Lyon, D., Junge, A., et al.: STRING v11: protein–protein association networks with increased coverage, supporting functional discovery in genome-wide experimental datasets. Nucleic Acids Research 47(D1), D607–D613 (2019)

62. E, W., Vanden-Eijnden, E.: Towards a theory of transition paths. Journal of Statistical Physics 123(3), 503–523 (2006).

63. Metzner, P., Schütte, C., Vanden-Eijnden, E.: Transition path theory for Markov jump processes. Multiscale Modeling & Simulation 7(3), 1192–1219 (2009).

64. Weiler, P., Lange, M., Klein, M., Pe’er, D., Theis, F.J.: CellRank 2: unified fate mapping in multiview single-cell data. Nature Methods 21(7), 1196–1205 (2024).

65. Kang, M., Gulati, G.S., Brown, E.L., Qi, Z., Avagyan, S., Almagro Armenteros, J.J., Gleyzer, R., Zhang, W., et al.: Improved reconstruction of single-cell developmental potential with CytoTRACE 2. Nature Methods 22(11), 2258–2263 (2025).

66. Wang, L., Trasanidis, N., Wu, T., Dong, G., Hu, M., Bauer, D.E., Pinello, L.: Dictys: dynamic gene regulatory network dissects developmental continuum with single-cell multiomics. Nature Methods 20(9), 1368–1378 (2023)

67. Xu, X., Liang, Y., Tang, M., Wang, J., Wang, X., Li, Y., Wang, J.: ScReNI: single-cell regulatory network inference through integrating scRNA-seq and scATAC-seq data. Genomics, Proteomics & Bioinformatics 23(4), qzaf060 (2025)

68. Burdziak, C., Zhao, C.J., Haviv, D., Alonso-Curbelo, D., Lowe, S.W., Pe’er, D.: scKINETICS: inference of regulatory velocity with single-cell transcriptomics data. Bioinformatics 39(Supplement_1), i394–i403 (2023)

69. Pevny, L., Simon, M.C., Robertson, E., Klein, W.H., Tsai, S.F., D’Agati, V., Orkin, S.H., Costantini, F.: Erythroid differentiation in chimaeric mice blocked by a targeted mutation in the gene for transcription factor GATA-1. Nature 349(6306), 257–260 (1991)

70. Scott, E.W., Simon, M.C., Anastasi, J., Singh, H.: Requirement of transcription factor PU.1 in the development of multiple hematopoietic lineages. Science 265(5178), 1573–1577 (1994)

71. Zhang, Z., Yang, C., Zhang, X.: scDART: integrating unmatched scRNA-seq and scATAC-seq data and learning cross-modality relationship simultaneously. Genome Biology 23, 139 (2022)

72. Metzner, P., Schütte, C., Vanden-Eijnden, E.: Transition path theory for Markov jump processes. Multiscale Modeling & Simulation 7(3), 1192–1219 (2009)

